# Zootechnical performances of different carbon sources on biofloc composition, growth of Tilapia (*Oreochromis mossambicus*) and water quality

**DOI:** 10.64898/2026.12.15.774106

**Authors:** Mallawa Arachchige Amanda Prasasthi, Pathmalal Marakkala Manage, Epasinghe Arachchige Don Manoshantha Epasinghe, Fathima Sumaiya Idroos

**Affiliations:** Centre for water quality and Algae research, Department of Zoology, Faculty of Applied Sciences, University of Sri Jayewardenepura, Sri Lanka; National Aquatic Resources Research and Development Agency, Sri Lanka

**Keywords:** Biofloc, Oreochromis mossambicus, Wheat flour, Rice bran, Molasses

## Abstract

The purpose of the present study was to evaluate the physicochemical properties of bioflocs produced using locally available economical carbon sources, and their potential to support as an additional proteinaceous feed for enhancing growth of *Oreochromis mossambicus* and maintaining water quality in zero-water-exchange culture systems. Three carbon sources: Wheat Flour (WF), Molasses (MOL), and Rice Bran (RB), were tested alongside water exchanged control with three replicate tanks per treatment. Mixed-sex *O.mossambicus* fingerlings with initial weight±SD of 3.6±0.2 g was stocked to each tank at a density of 40 fish m^-3^. Water exchange was omitted in the three biofloc treatments and the carbon to nitrogen ratio was maintained at 15:1. Throughout the culture period, fish weight was measured weekly and treatment effects were evaluated using one-way ANOVA (P<0.05). Proximate composition analysis revealed a significantly higher protein contents in WF (19.24±0.40 %) and RB (18.18±0.50 %) bioflocs. Scanning electron microscopy (SEM) images revealed morphological differences among the biofloc treatments. Analysis of the bacterial community in the RB biofloc identified Proteobacteria as the dominant phylum, followed by Cyanobacteria. Among the treatments, RB yielded, the highest total weight gain (90.53±0.39 %) and specific growth rate (4.21±0.07 %), together with the lowest feed conversion ratio (0.59±0.01). Overall dissolved oxygen (DO) and total ammonia nitrogen (TAN) concentrations differed significantly among treatments, with lower mean concentrations observed in the biofloc treatments than in the control. Repeated-measures ANOVA further revealed significant treatment × time interactions for pH and TAN. Overall, rice bran showed promising results as a locally available carbon source for biofloc-based culture of *O. mossambicus*, with favourable growth performance and feed utilisation under experimental conditions. Further studies incorporating replicated microbial community analyses across all carbon treatments are needed to clarify the relationship between carbon-source selection, biofloc microbial composition, and fish performance.

## 1. INTRODUCTION

Biofloc technology (BFT) is an aquaculture approach that has gained considerable attention as a potential means of addressing the environmental, social, and economic challenges associated with the continued expansion of the aquaculture industry. BFT enhances water quality by promoting the growth of microbial communities that utilise organic matter and nitrogenous waste, thereby facilitating nutrient cycling and reducing the accumulation of potentially harmful nitrogenous compounds through the balancing of carbon and nitrogen. At the same time, the resulting microbial biomass can provide an additional source of nutrients for cultured organisms (Manan et al., 2016; McCusker et al., 2023; Yu et al., 2023). Bioremediation is therefore one of the major mechanisms underlying BFT, whereby microorganisms contribute to the transformation and removal of organic and inorganic wastes within the culture system. By retaining nutrients within the production system and reducing the requirement for frequent water exchange, BFT may contribute to reduced water consumption and nutrient discharge from aquaculture systems.

Under high stocking densities, BFT systems generally operate with zero or minimal water exchange, allowing nutrients to be recycled and reused within the culture system. This characteristic has contributed to the recognition of BFT as an alternative approach to more conventional aquaculture production systems. When establishing a biofloc culture system, continuous aeration and adequate mixing of the water column are essential for maintaining microbial aggregates in suspension and supporting microbial processes. Constant particle movement prevents bioflocs from settling and undergoing excessive decomposition, while also promoting contact among microorganisms, organic matter, and dissolved nutrients. However, increasing concentrations of suspended particles and microbial biomass can increase oxygen demand and consequently affect dissolved oxygen availability. A higher carbon-to-nitrogen (C) ratio may also promote greater biofloc development, particularly under conditions where dissolved oxygen availability becomes limiting (Avnimelech, 1999; Dauda et al., 2018a). In addition, the degree of mixing can influence biofloc size by affecting the balance between aggregation and breakage processes (Chaignon et al., 2002; De Schryver et al., 2008).

Microbial bioremediation is particularly important in intensively stocked aquaculture systems because uneaten feed, faeces, and metabolic waste can contribute to the accumulation of nitrogenous compounds, particularly ammonia. In conventional aquaculture systems, water exchange and other treatment approaches are commonly used to control the accumulation of inorganic nitrogen. In BFT systems, however, nitrogenous waste can be removed through several pathways, including photoautotrophic assimilation by algae, autotrophic conversion of ammonia to nitrate through nitrification, and heterotrophic assimilation of ammonia nitrogen into microbial biomass (Ebeling et al., 2006). The microbial biomass produced through these processes becomes incorporated into bioflocs and may subsequently be consumed by cultured fish, providing a mechanism for nutrient recycling and potentially contributing to feed utilisation (Avnimelech, 2007). The effectiveness of these processes is influenced by the C ratio, carbon source, microbial community, feeding regime, stocking density, aeration, and other environmental conditions (Crab et al., 2010a; Serra et al., 2015; Dauda et al., 2017; De Schryver et al., 2008).

The suitability of BFT for a particular culture species also depends on its physiological characteristics, feeding behaviour, and ability to tolerate elevated concentrations of suspended particulate matter. Species such as tilapia, carp, and shrimp have physiological adaptations that make them suitable for biofloc-based culture systems (Emerenciano et al., 2013a; Hargreaves 2013). Tilapia are tropical and subtropical fish native to Africa and the Middle East and have subsequently been introduced to aquaculture systems worldwide (Watanabe et al., 2002). They are the world’s most productive and frequently traded fish, and their commercial cultivation has expanded considerably over recent decades (Gupta and Acosta, 2004). Most tilapia species perform well at temperatures between approximately 25 and 30°C because of their tropical origin, although their tolerance limits vary among species and strains (Cnaani et al., 2000). Tilapia have also demonstrated considerable tolerance to variation in water quality, contributing to their widespread use in aquaculture. Their capacity to consume microbial aggregates is particularly relevant to BFT, as microbial flocs can contribute substantially to the nutrient supply of tilapia cultured in biofloc systems (Avnimelech, 2007). Consequently, tilapia have been widely used to investigate the effects of carbon sources, C ratios, biofloc characteristics, water quality, and microbial processes on aquaculture production (Hargreaves 2013; Khanjani et al., 2022). Nevertheless, responses to BFT may vary among species and culture conditions, highlighting the importance of evaluating individual target species.

Among the factors affecting the performance of BFT systems, the type and amount of supplemental carbon are particularly important. The carbon source influences microbial growth, carbon and nitrogen utilisation, biofloc formation, microbial community structure, and potentially the nutritional composition and physical characteristics of the resulting bioflocs (Crab et al., 2010a; Serra et al., 2015). Different carbon sources, including molasses, wheat-based materials, starch-containing substrates, and rice bran, differ in their chemical composition and availability to microorganisms and may therefore produce different outcomes even when similar conditions are maintained. Previous studies have demonstrated that the characteristics of the carbon source can influence microbial communities, biofloc nutritional quality, nitrogen removal, and fish production performance (Crab et al., 2010b; Serra et al., 2015; Abakari et al., 2021; Khanjani et al., 2022). Modification of the microbial community may in turn influence the nutritional composition and structural properties of bioflocs and their potential contribution to fish growth and feed utilisation (De Schryver et al., 2008; Abakari et al., 2022). Therefore, the selection of locally available and relatively inexpensive carbon sources is of practical importance for developing economically feasible BFT systems, but their suitability should be evaluated using multiple indicators rather than growth performance alone.

Oreochromis mossambicus is an important cultured tilapia species, although its growth rate and productivity may be lower than those of some other commercially important tilapia species. Improving the efficiency of its culture therefore requires production approaches that can enhance nutrient utilisation while maintaining suitable environmental conditions. In this context, BFT may provide an opportunity to improve the utilisation of O. mossambicus through simultaneous microbial nutrient recycling, water-quality management, and production of consumable microbial biomass. However, the effects of different locally available carbon sources on the nutritional characteristics and structure of bioflocs, associated microorganisms, water quality, and growth performance of O. mossambicus require further evaluation.

Although numerous studies have investigated BFT in tilapia aquaculture, comparatively limited information is available on the performance of different locally available carbon sources when multiple aspects of the culture system are evaluated together. In particular, comparing carbon sources under the same experimental C conditions can provide useful information on their relative effects on biofloc nutritional composition, morphology, microbial characteristics, water quality, and fish performance. Therefore, the present study investigated the effects of wheat flour (WF), molasses (MOL), and rice bran (RB) as supplemental carbon sources on the proximate composition and morphology of bioflocs, the bacterial community associated with the RB treatment, water-quality parameters, and the growth performance and feed utilisation of O. mossambicus. The study aimed to identify a locally available and cost-effective carbon source capable of supporting biofloc development while maintaining suitable water quality and improving production performance under the experimental culture conditions.

## 2. MATERIAL AND METHODS

### 2.1 Initial floc preparation

The experiment was carried out in fiberglass indoor tanks (1500 L each) set up at the Inland Aquaculture Research and Development Department (IARAD) of the National Aquatic Resources Research and Development Agency (NARA), Sri Lanka. For the initial biofloc development, seven inoculation tanks with a total volume of 800 L were prepared before the experiment. Mud and pond bottom materials collected from NARA Regional Research Centre in Panapitiya, Sri Lanka, were used to inoculate the tanks. Tanks were kept under constant high aeration (Avnimelech, 1999, De Schryver et al., 2008), and the carbon to nitrogen ratios (C:N) were maintained at 20:1 until the biofloc was fully developed.

### 2.2 Fish stocking, tank management, and experimental design

Four treatments, including the control, were established in triplicate, resulting in a total of twelve (12) tanks in the experimental setup. Each tank in the setup was filled with 1000 L of de-chlorinated, UV treated freshwater. Continuous aeration was maintained 24 hours a day throughout the experimental period. All experimental tanks were inoculated with 5% to 10% of the biofloc prepared previously. The three treatment groups received wheat flour (WF), sugarcane Molasses (MOL), and rice bran (RB) as carbon sources to generate bioflocs. Control tanks were maintained with no additional carbon input. MOL and WF were applied directly to the appropriate treatment tanks without pre-treatment. However, RB was prepared following the method described by Dauda et al. (2017) with minor treatment modifications. Rice bran was dried, ground to a fine powder, passed through a 0.5 mm sieve, and then directly added to the tanks.

To achieve a density of 40 fishm^-3^ (40 fish per tank), acclimated mixed-sex *Oreochromis mossambicus* fingerlings with an initial weight ± SD of 3.6 ± 0.2 g were randomly stocked in all 12 experimental tanks. The fish were fed a commercial fish feed containing 40% crude protein (CP) (APEX Fish Feed, Bright Aqua®, Sri Lanka) at 3% of their body weight, twice daily at 08:00 and 16:00, throughout the experimental period. Daily feed input was measured and recorded for each tank, and the feeding ration was adjusted every two weeks following fish sampling and weighing.

The nitrogen contribution from the feed was estimated by assuming that nitrogen accounted for 16% of the crude protein content (Craig and Helfrich, 2002). The estimated amount of feed-derived nitrogen entering the water was calculated by assuming that 75% of the feed nitrogen was released as waste, including nitrogen from uneaten feed and fish excretion (Piedrahita, 2003). The additional carbon required to achieve a target carbon-to-nitrogen (C) ratio of 15:1 was then calculated based on the estimated nitrogen waste and the available organic carbon content of each carbon source. The required amounts of WF, MOL, and RB were added daily, two hours after the first feeding, following Ekasari et al. (2014). Before addition, each carbon source was thoroughly mixed with tank water and then distributed over the tank surface. The fish consumed the commercial diet without observed feed rejection, and daily mortality was recorded to calculate survival rate.

No water exchange was performed in the biofloc treatment tanks during the experimental period. Water was added only to compensate for losses due to evaporation and water removed during water-quality and biofloc measurements (Dauda et al., 2018a). In the control tanks, 60–70% of the water was exchanged when the ammonia concentration exceeded 1 mg L⁻¹ (Minabi et al., 2020). Agricultural lime was not routinely added to control pH. However, during the fifth week, locally sourced agricultural lime was added to the tanks to help maintain pH following the detection of high ammonia-nitrogen concentrations. The fish were reared under these conditions for 60 days.

### 2.3 The biofloc analysis

#### 2.3.1 Biofloc proximate composition determination

On the day 60, the fish were removed, the aeration was switched off, and the flocs were allowed to settle. The flocs were then harvested and stored at -20 °C until the biochemical composition analysis was completed. Samples collected from the three replicate tanks of each treatment were analysed separately, with each tank representing an independent biological replicate (n = 3). Crude protein, crude lipid, fibre, and ash contents were determined on a dry matter basis, while moisture content was measured separately, according to the methods described by AOAC (2000). Total carbohydrate content was calculated by difference as 100 − (% crude protein + % crude lipid + % ash) (Romano et al., 2018). Before analysis, a sufficient amount of the harvested bioflocs were ground and homogenized well-using mortar and pestle. The samples were then oven-dried at 70 °C for 10 minutes with the Electric oven LABTECH LDO-100E. (Daihan Labtech Co. LTD, Korea) before the determination of crude protein, crude lipid, fibre, and ash contents.

#### 2.3.2 Morphological analysis using scanning electron microscope (SEM) images

Scanning Electron Microscopic (SEM) images were used to examine the morphology of biofloc samples. Since qualitative SEM analysis was performed, samples were collected from the replicate tanks within each treatment were pooled before sample preparation and imaging. These samples were oven-dried for 15 minutes at 60 °C before being gold-coated to create a gold plasma for SEM analysis. A benchtop SEM (CARL ZEISS EVO 18 Scanning Electron Microscope) from the Department of Material Sciences at the University of Moratuwa was used for SEM imaging.

#### 2.3.3 Analysis of the highest performing biofloc’s microbial community

Bacterial community analysis was performed on a biofloc sample from the rice bran (RB) treatment, which showed favourable growth performance. The DNeasy power soil kit was used to extract DNA according to the manufacturer’s instructions. Polymerase chain reaction (PCR) was performed to confirm the presence of the bacterial 16S rRNA gene. The 27F forward primer (5’-AGAGTTTGATYMTGGCTCAG-3’) and 1492R reverse primer (5’- TACCTTGTTAYGACTT-3’) were used, where Y represents C or T and M represents A or C).

To characterise the bacterial community associated with the selected biofloc sample, a metagenomic study was conducted in Genelabs Medical Laboratory, Sri Jayawardenapura Kotte, Sri Lanka. The sequence-analysis records include taxonomic assignments corresponding to six hypervariable regions of the bacterial 16S rRNA gene (V2, V3, V4, V6- V7, V8 and V9), together with a combined consensus taxonomic classification. Bioinformatics analysis was performed using the Ion Reporter 16S Metagenomics workflow (Thermo Fisher Scientific), with taxonomic classification based on the MicroSEQ ID and Greengenes reference databases. Taxonomic assignments from the individual hypervariable regions were integrated into a consensus classification, and bacterial community composition was characterised at the phylum, family, genus and species levels, where reliable assignments were possible. Relative abundances were determined from the available sequence-count and taxonomic classification data.

### 2.4 Fish growth and feeding performance

Fish measurements were taken weekly throughout the experimental period. From the fifth week onwards, fish were temporarily anaesthetized by immersion in a separate container containing MS-222 (TMS-Tricaine methanesulfonate) solution before taking measurements.

Following measurement, fish were allowed to recover and were subsequently returned to their respective experimental tanks. Growth performance and feeding parameters were calculated using the equations described by Romano et al. (2018).

Fish mortality was monitored daily throughout the experimental period. Percentages of the survival rate was calculated for each experimental tank as the number of fish surviving at the end of the trial divided by the initial number of fish stocked, multiplied by 100.

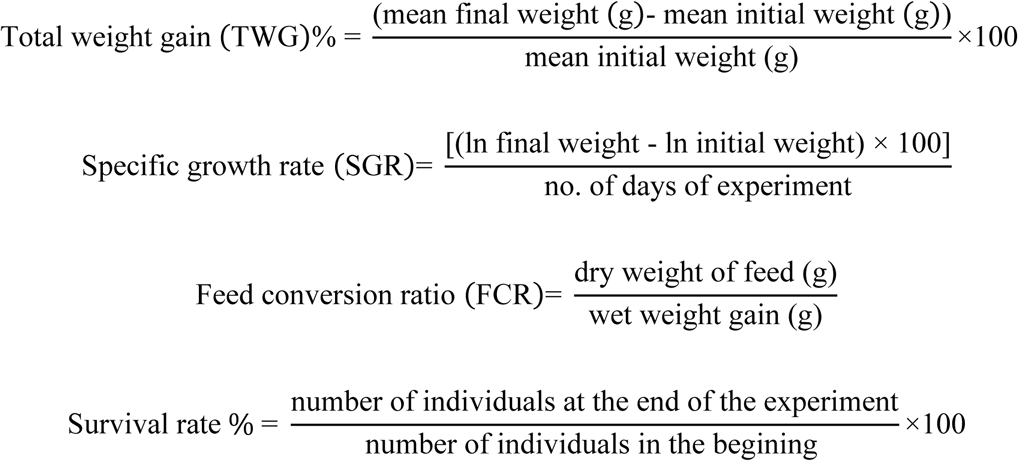

### 2.5 Assessment of water quality parameters

Daily measurements of dissolved oxygen (DO), temperature, and pH were taken during the 60-day experiment. The DO values were determined using a HACH HQ30d portable multimeter (HACH, Loveland, Colorado, United States) temperature and pH readings were obtained by an edge-multiparameter pH meter-HI2020 (HANNA instruments, Woonsocket, Rhode Island, United States). The spectrophotometer Hach DR6000 UV-Vis spectrophotometer (Hach Company, Loveland, Colorado, USA) measured total ammonia nitrogen (TAN) once a week using standard methods.

### 2.6 Statistical analysis

The data are presented as mean and standard deviation. The results were checked for normality and heterogeneity of variances before statistical analysis, and data transformation was performed as needed. A one-way ANOVA was used to examine all of the normally distributed parameters. If significant differences (p < 0.05) were identified, a Tukey HSD multiple comparison test was applied to determine the differences between treatments. A nonparametric test (Kruskal Wallis) was used if normality could not be assumed. SPSS version 21 was used for all of the analyses.

Regarding the water quality study, each experimental tank was considered an independent experimental unit, with three replicate tanks per treatment (n = 3). Overall treatment comparisons were performed using the eight-week mean calculated for each tank. One-way ANOVA was applied to temperature, while Kruskal–Wallis tests were used for pH, DO and TAN. Additionally, repeated-measures ANOVA was used to examine the effects of treatment, time and their interaction on weekly water-quality measurements, with Greenhouse–Geisser corrections applied to time-related effects.

## 3. RESULTS

### 3.1 Biofloc composition analysis

#### 3.1.1 Determination of proximate composition of biofloc

Biofloc proximate composition, of different experimental treatments: wheat flour (WF), rice bran (RB) and molasses (mol) are shown in Table 1. The crude lipid content did not differ significantly, among treatments (*p* = 0.468), Whereas crude protein, crude fibre, ash, moisture, and calculated carbohydrate content differed significantly between the treatment groups (P < 0.05). The results of the mean comparison within the treatment groups according to the Tukey HSD post-hoc multiple comparison is as follows. MOL treatment showed a significantly lower Crude protein content, whereas WF and RB showed no statistically significant differences. There were no statistically significant differences of crude fibre content between the RB and MOL treatments. WF, on the other hand, had a significantly lower crude fibre content than the other treatments. All treatment groups (WF, RB, MOL) had statistically significant differences in ash, moisture, and carbohydrate content in the floc samples, and MOL had significantly low ash and moisture content. In contrast, WF had the highest value among the treatments. However, the treatments had the opposite effect in terms of carbohydrate content. MOL reported the highest carbohydrate values in the floc samples, while WF reported the lowest.

**Table 1.**
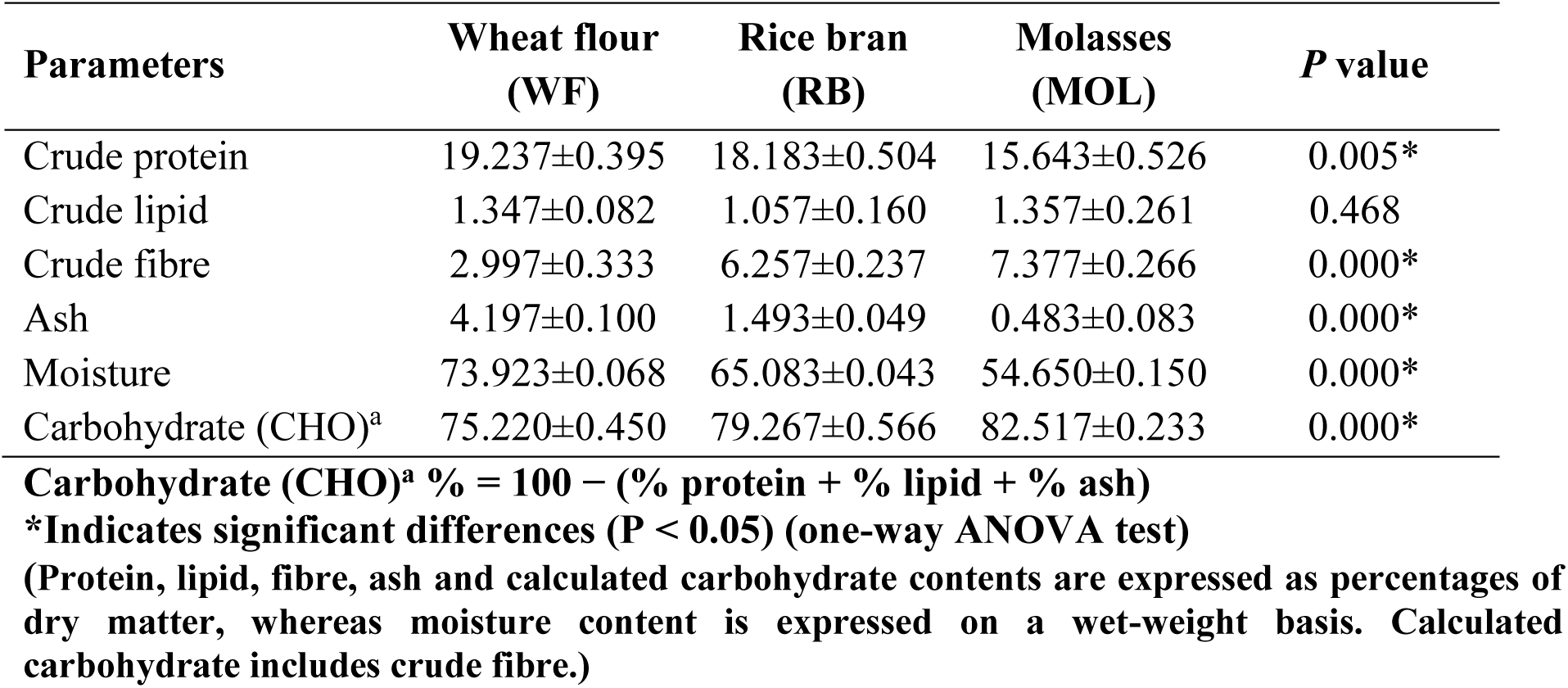
Proximate composition of bioflocs collected from *Oreochromis mossambicus* culture systems using different carbon sources: wheat flour (WF), rice bran (RB), and molasses (MOL), after 8 weeks of culture. Values are presented as mean ± SE.

#### 3.1.2 Physical structure of bioflocs treated with different carbon sources

Figure 1 shows SEM images of biofloc samples from the three treatments (WF, RB, and MOL) at magnifications of 0.5 K, 1 K, 1.5 K, and 2.5 K. The bioflocs exhibited differences in their structural characteristics among treatments. WF-treated bioflocs showed a relatively spongy, irregular structure, whereas MOL-treated bioflocs appeared more compact and densely arranged. In contrast, RB-treated bioflocs exhibited microcanalicular structures with visible spaces and cavities. Spherical and irregularly shaped bacterial-like cells were observed scattered across the biofloc surfaces. Higher-magnification images provided greater detail of the surface morphology and structural arrangement. Overall, the SEM observations revealed differences in the qualitative morphology of bioflocs among the three carbon-source treatments.

**Fig. 1.**
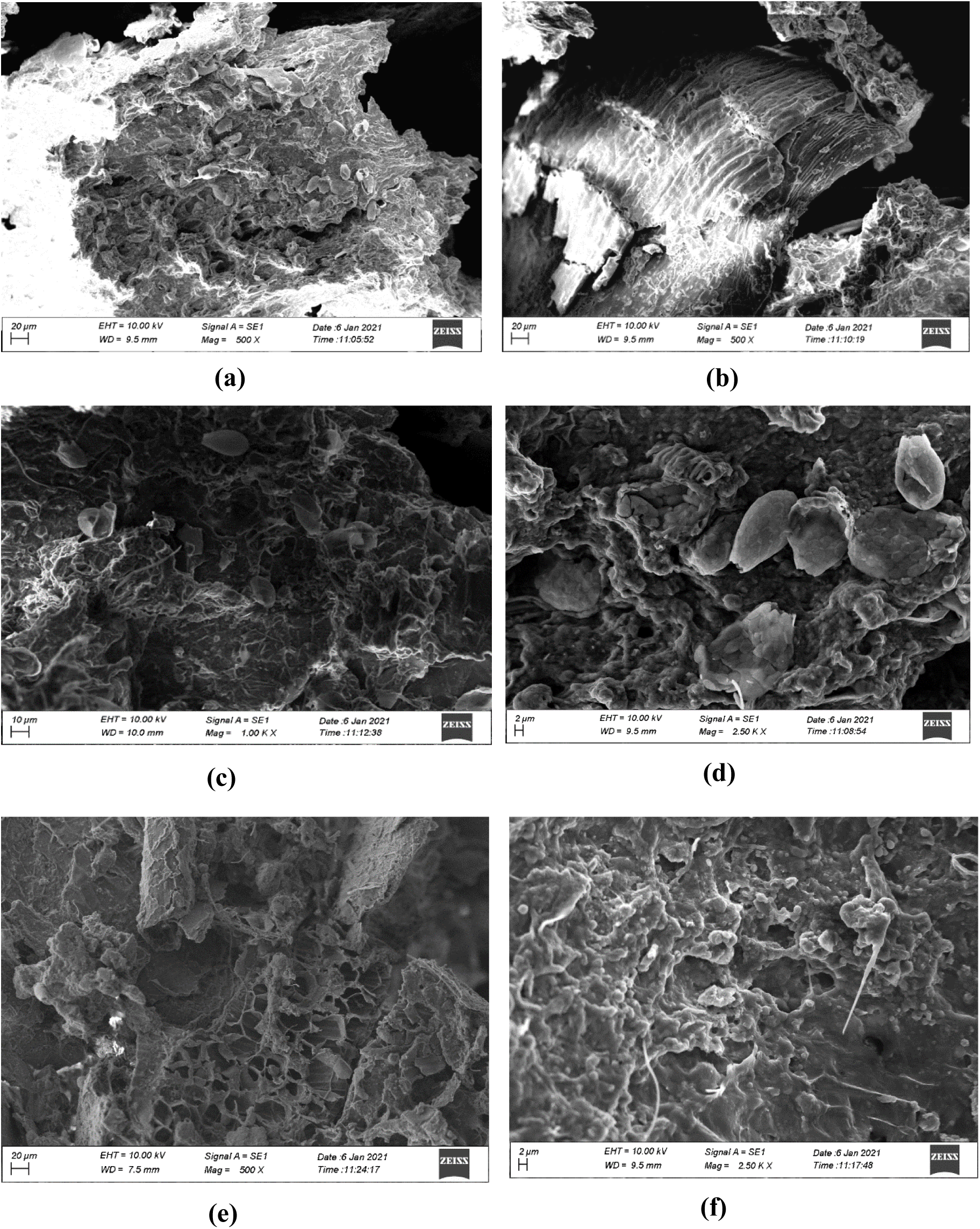
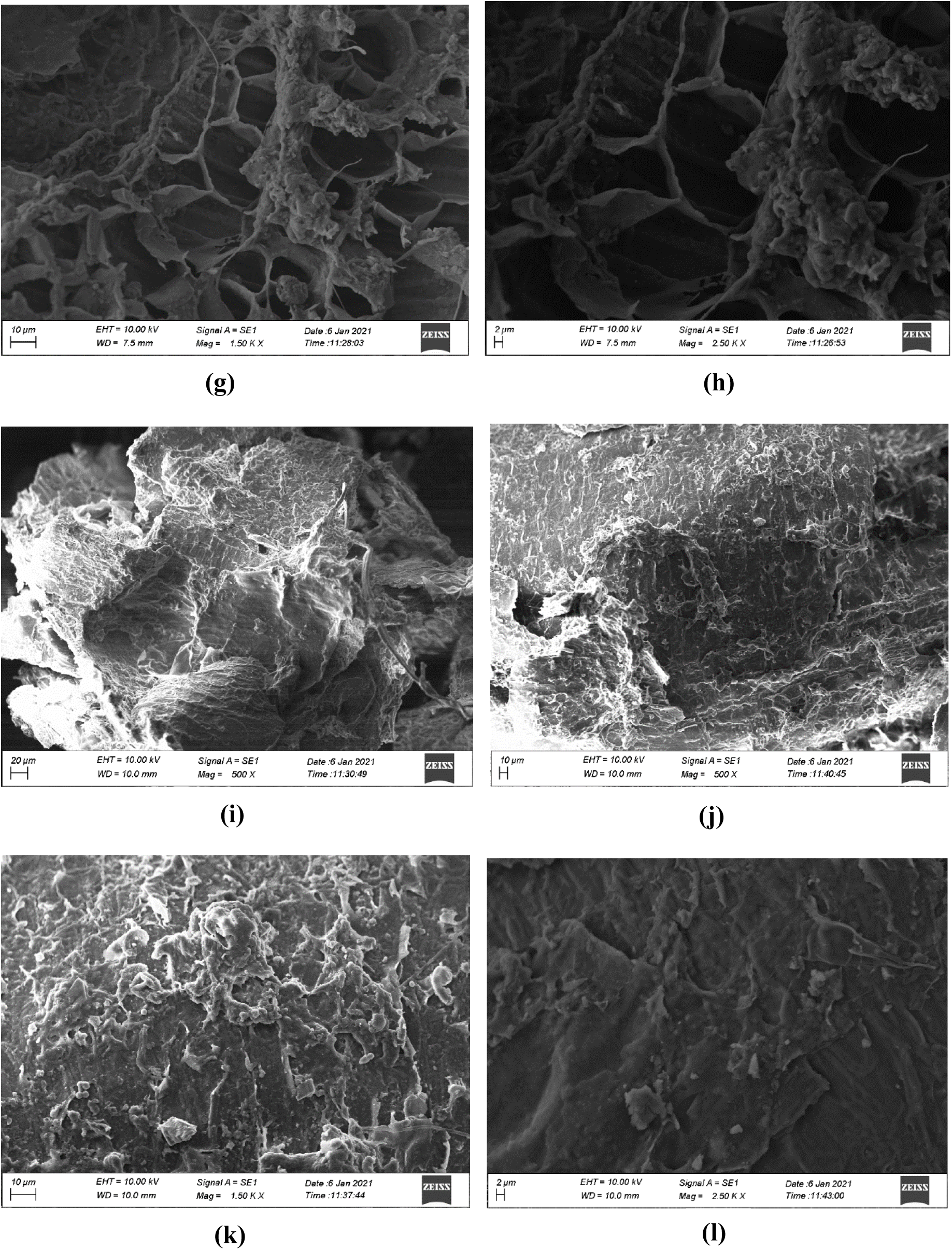
SEM images of floc samples (Wheat Flour (WF), Rice Bran (RB), Molasses (MOL)) at four magnifications (a) WF (0.5K×) (b) WF (0.5K×) (c) WF (1K×) (d) WF (2.5K×) (e) RB (0.5K×) (f) RB (2.5K×) (g) RB (1.5K×) (h) RB (2.5K×) (i) MOL (0.5K×) (j) MOL (0.5K×) (k) MOL (1.5K×) (l) MOL (2.5K×)

#### 3.1.3 Metagenomic microbial analysis

The taxonomic composition of the microbiota in the RB biofloc sample is presented in Fig. 2. The consensus taxonomic classification contained 43,333 taxonomically assigned reads distributed across nine bacterial phyla. Proteobacteria was the predominant phylum (54.16%), followed by Cyanobacteria (42.87%) and Actinobacteria (0.93%). Bacteroidetes, Firmicutes and the remaining phyla occurred at lower relative abundances.

**Fig. 2.**
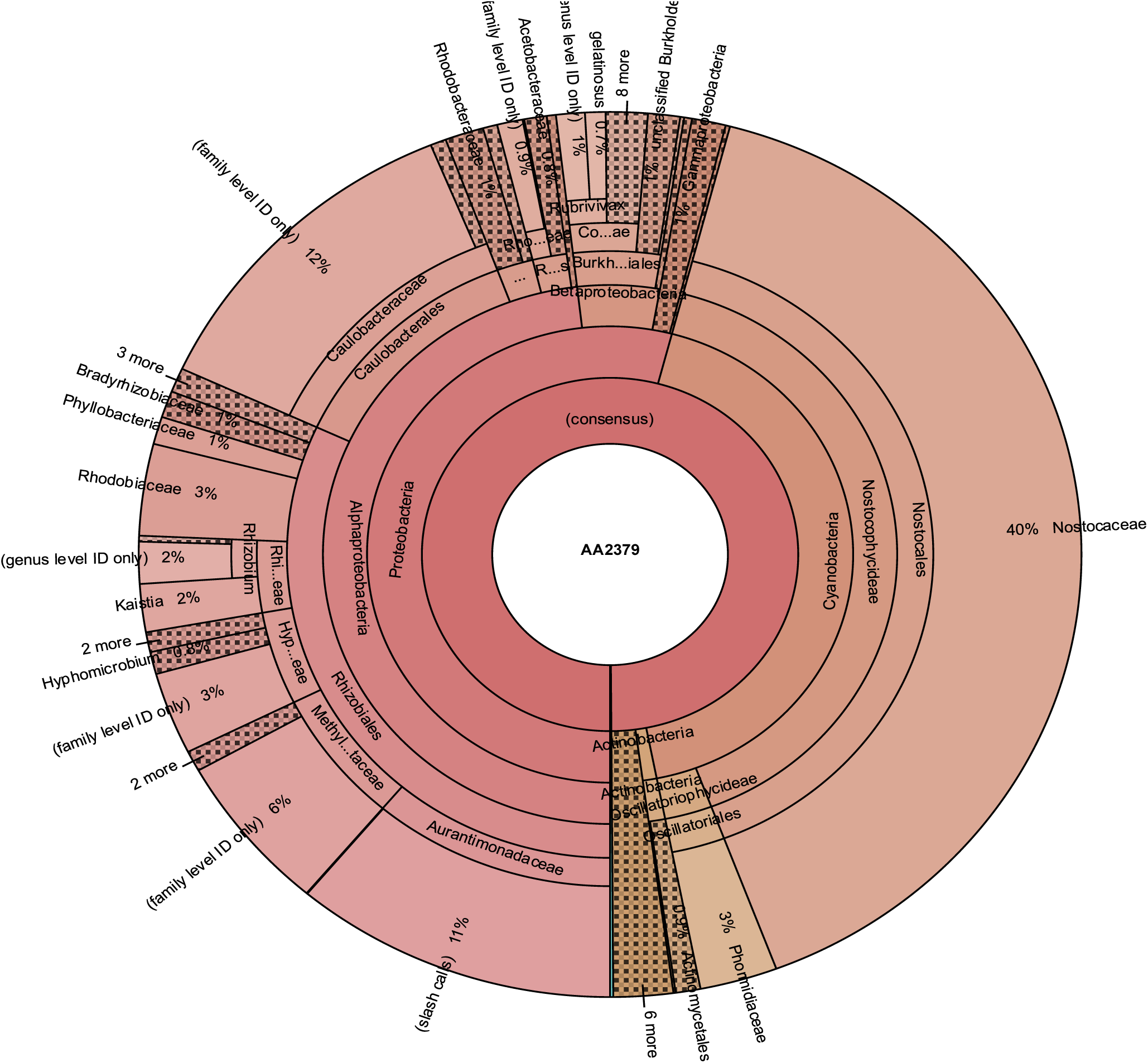
Pie chart showing the percentage relative abundance of bacterial families detected from RB biofloc

At the family level, Nostocaceae was the most abundant family (40.21 %) followed by Caulobacteraceae (12.46 %), Aurantimonadaceae (11.14 %), Methylocystaceae (6 - 10 %), Hyphomicrobiaceae (3.8 - 5 %), Rhizobiaceae (2 - 4 %), Oscillatoriales (3%), Rhodobiaceae (3 %), Phyllobacteriaceae (1 %) and Rhodobacteraceae (1 %). The remaining families each accounted for less than 1% of the relative abundance. Although 16S rRNA gene sequencing does not enable reliable species-level identification for all detected taxa, the species-level OTU table contained 34 taxonomic entries, of which 31 were assigned species names, while three remained identified only at the genus level. These taxonomic assignments are presented in Table 2 and should be interpreted cautiously because closely related bacterial species cannot always be distinguished using 16S rRNA gene sequences.

**Table 2:**
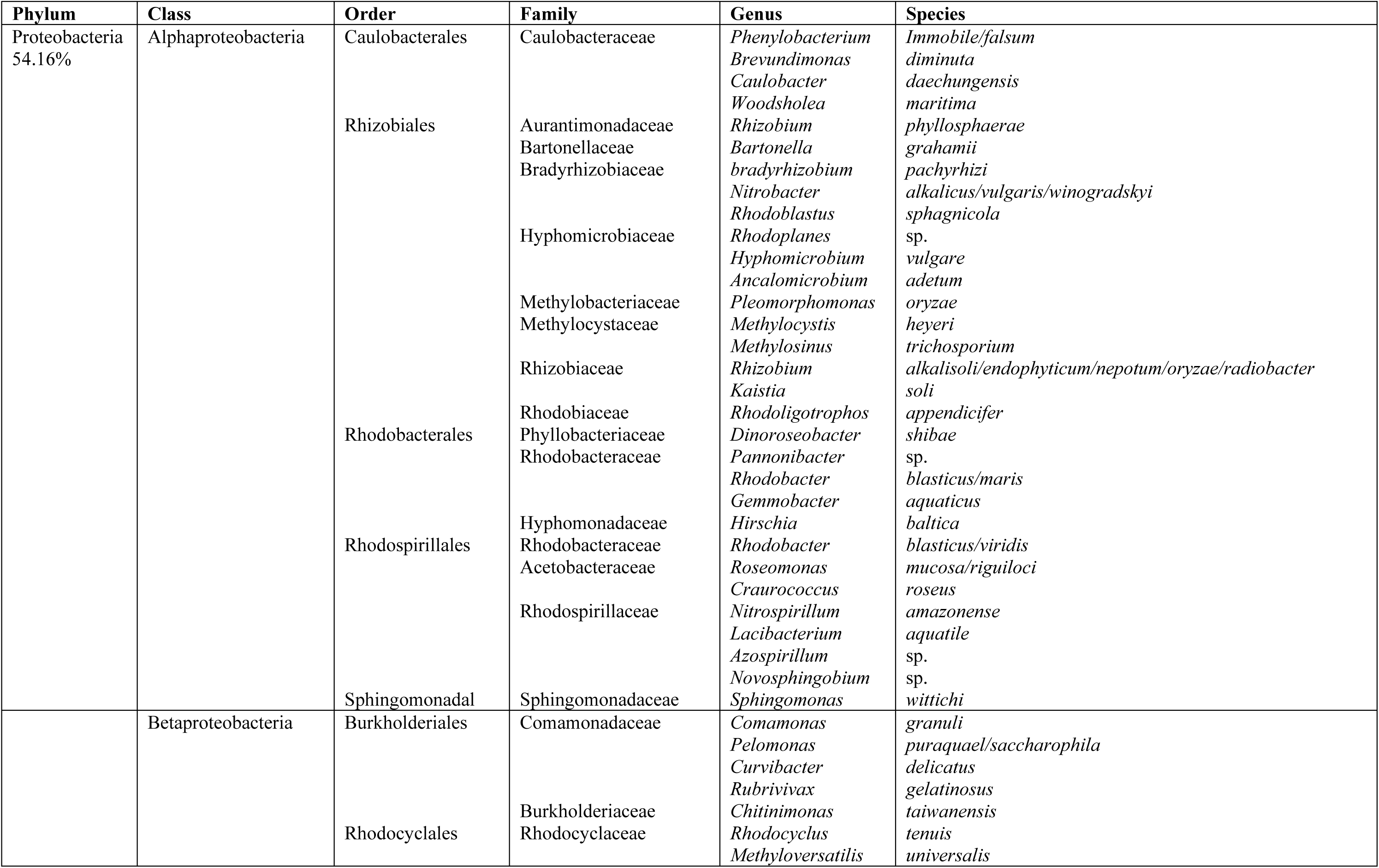
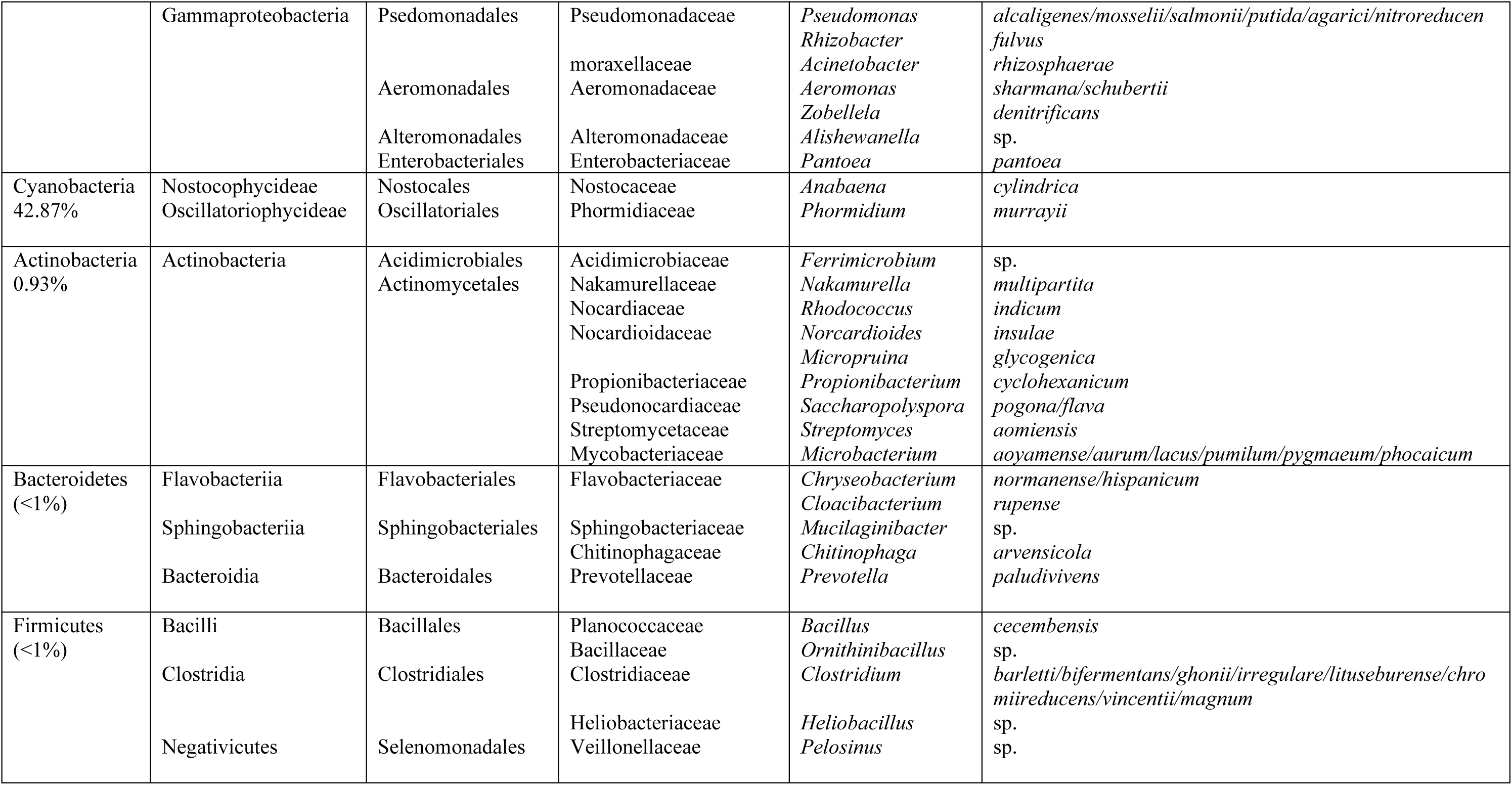
Bacterial taxonomic assignments obtained from the consensus 16S rRNA gene analysis of the rice bran (RB) biofloc sample.

### 3.2 Growth performance parameters

The growth parameters of *O.mossambicus* reared in the control and in biofloc treatments (WF, RB, MOL) is presented in Table 3. One-way ANOVA revealed significant differences among the four treatment groups in all growth parameters examined (*p* < 0.05). Tukey’s HSD post-hoc comparisons showed that total weight gain (TWG) was significantly lower in the control group than in the biofloc treatment groups. Among the treatments, total weight gain TWG did not differ significantly between WF and MOL, whereas RB exhibited the highest value. The feed conversion ratio (FCR) was significantly lower in RB than in the other biofloc treatments, while the control group exhibited the highest FCR. Similarly, the specific growth rate (SGR) was significantly higher in RB than in WF and MOL, whereas the control group showed the lowest SGR.

**Table 3.** Mean (±SE) growth production parameters and survival of *Oreochromis mossambicus* juveniles reared in the control and biofloc tanks using wheat flour (WF), rice bran (RB) and molasses (MOL) as carbon sources in treatments after 8 weeks of the experimental period.

| **Parameters** | **Wheat flour (WF)** | **Rice bran (RB)** | **Molasses (MOL)** | **Control (CON)** | **P values** |
|---|---|---|---|---|---|
| **Total Weight Gain (TWG) (%)** | 83.180±1.670 | 90.527±.394 | 79.638±0.717 | 74.046±1.300 | 0.000* |
| **Feed Conversion Ratio (FCR)** | 0.843±0.069 | 0.588±0.005 | 0.983±0.038 | 1.083±0.025 | 0.000* |
| **Specific Growth Rate (SGR) (%)** | 3.202±0.183 | 4.211±0.074 | 2.844±0.064 | 2.413±0.091 | 0.000* |
| **Survival** | 45.291±1.703 | 78.095±0.952 | 89.709±0.983 | 63.817±0.534 | 0.000* |

**\*Indicates significant differences (P < 0.05) (one-way ANOVA test**

Survival varied considerably among the experimental treatments (Table 3). The highest reported survival was observed in the MOL treatment (89.71 ± 0.98%), followed by RB; 78.10 ± 0.95%, the control (63.82 ± 0.53%), and WF; 45.29 ± 1.70%. These values correspond to estimated mortality rates of 10.29%, 21.90%, 36.18%, and 54.71%, respectively. Notably, although RB exhibited the highest total weight gain and specific growth rate and the lowest reported feed conversion ratio, MOL demonstrated the highest survival.

### 3.3 Water quality parameters

Changes in the water quality including temperature, pH, dissolved oxygen (DO) and total ammonia nitrogen (TAN) in the treatments throughout the 8 weeks monitoring period are shown in Fig. 3. Table 4 presents the overall mean values (± SE) of these water-quality parameters during the monitoring period.

**Fig. 3.**
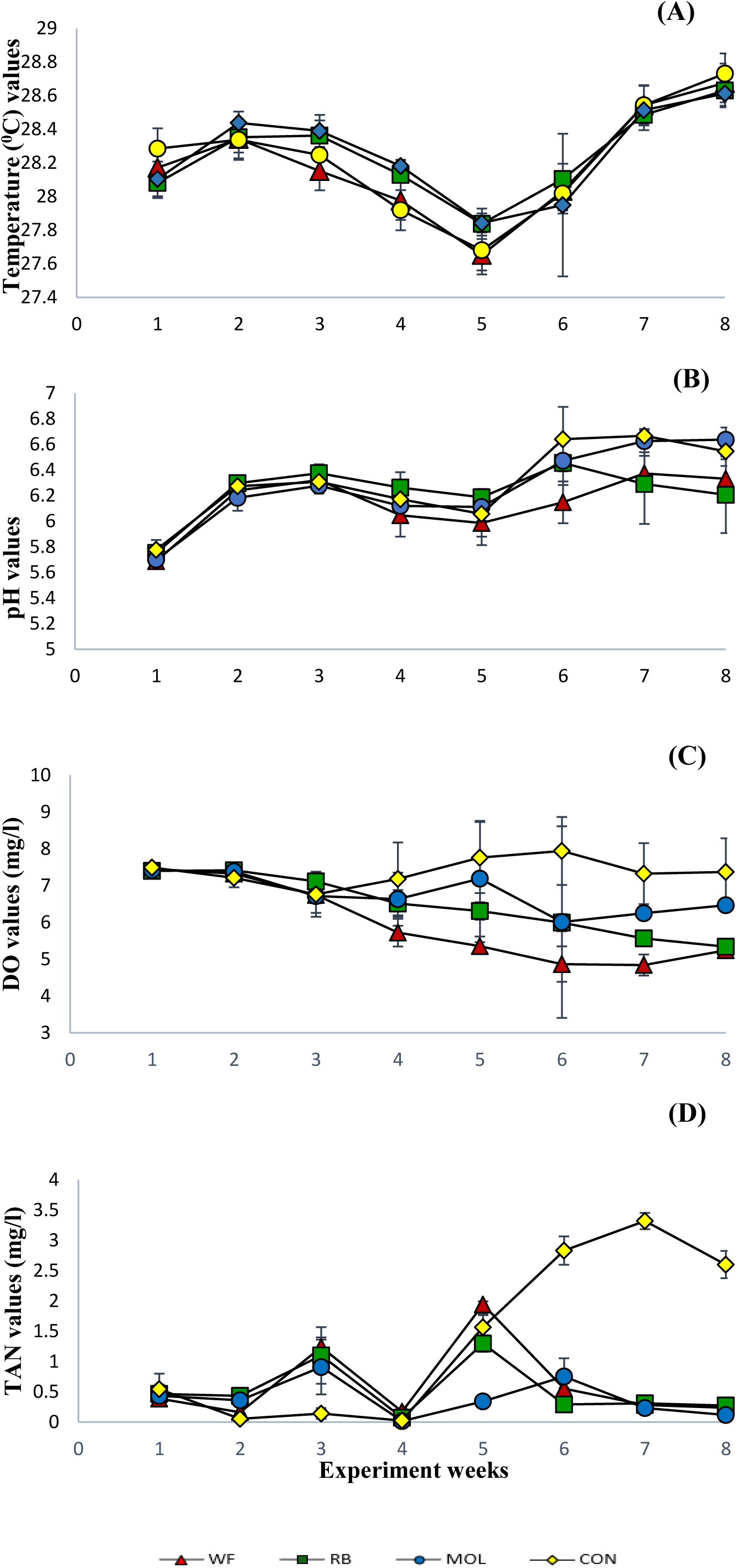
**Graphs showing the weekly variations in water-quality parameters** in the Wheat Flour (WF), Rice Bran (RB), Molasses (MOL) and Control (CON) treatments over 8 weeks of the experimental period: (A) Mean temperature (B) Mean pH (C) Mean Dissolve Oxygen (DO) and (D) Mean total ammonia nitrogen (TAN). Error bars represent standard deviations (*n* = 3 tanks per treatment)

**Table 4.** Mean (±SE) water quality parameters in the control and biofloc tanks using wheat flour (WF), rice bran (RB) and molasses (MOL) as carbon sources in treatments after 8 weeks of the experimental period.

| **Parameters** | **Wheat flour (WF)** | **Rice bran (RB)** | **Molasses (MOL)** | **Control (CON)** | ***P* values** |
|---|---|---|---|---|---|
| **Temperature (<sup>0</sup>C)** | 28.193±0.011 | 28.248±0.015 | 28.221±.024 | 28.254±.043 | 0.396 |
| **pH** | 6.143±0.048 | 6.230±0.065 | 6.266±0.003 | 6.306±0.048 | 0.172 |
| **Dissolved oxygen (DO) (mgl<sup>-1</sup>)** | 5.944±0.063 | 6.458±0.104 | 6.759±0.391 | 7.382±0.344 | 0.038**\*** |
| **Total ammonia nitrogen (TAN) (mgl<sup>-1</sup>)** | 0.621±0.055 | 0.531±0.013 | 0.395±0.049 | 1.385±0.036 | 0.022**\*** |

**\*Indicates significant differences (P < 0.05) (one-way ANOVA for Temperature and Kruskal-Wallis for pH, DO and TAN)**

One-way ANOVA indicated that temperature did not differ significantly among treatments (p = 0.396). Similarly, Kruskal–Wallis tests showed no significant differences in pH (p = 0.172). However, significant differences were observed in DO (p = 0.038) and TAN (p = 0.022) among the treatment groups. Mean DO concentrations were highest in the control group (CON), followed by MOL, RB and WF. The highest mean TAN concentration was recorded in CON, followed by WF, RB and MOL.

Additionally, repeated-measures ANOVA was performed to examine the effects of treatment, time and their interaction on weekly water-quality measurements (Table 5). Significant treatment effects were observed for DO (p = 0.030) and TAN (p < 0.001). Significant effects of time were observed for temperature (p < 0.001), pH (p < 0.001), DO (p = 0.004) and TAN (p < 0.001), although temperature remained relatively stable. Significant treatment × time interactions were observed for pH (p = 0.011) and TAN (p < 0.001), whereas those for temperature (p = 0.106) and DO (p = 0.051) did not reach statistical significance.

**Table 5.** Repeated-measures ANOVA results showing the effects of time and treatment × time interaction on water-quality parameters in the control and biofloc tanks using wheat flour (WF), rice bran (RB) and molasses (MOL) as carbon sources during the eight-week experimental period.

| **Parameters** | **Treatment (P value)** | **Time (P value)** | **Treatment × Time (P value)** |
|---|---|---|---|
| **Temperature (<sup>0</sup>C)** | 0.396 | <0.001* | 0.106 |
| **pH** | 0.166 | <0.001* | 0.011* |
| **Dissolved oxygen (DO) (mgl<sup>-1</sup>)** | 0.030* | 0.004* | 0.051 |
| **Total ammonia nitrogen (TAN) (mgl<sup>-1</sup>)** | <0.001* | <0.001* | <0.001* |

**\*Indicates significant effects (P < 0.05). Three independent tanks were used per treatment (n = 3). Greenhouse–Geisser corrections were applied to time-related effects.**

## 4. Discussion

Wheat flour (WF), rice bran (RB), and molasses (MOL) were selected as carbon sources because of their availability, cost-effectiveness, and differences in chemical composition. MOL is rich in readily available sugars, whereas WF is predominantly starch-based and RB contains a mixture of carbohydrates, fibre, protein, and lipids. These differences can influence carbon availability, microbial growth, and the resulting composition of bioflocs (Abakari et al., 2021; Rajkumar et al., 2016; McCusker et al., 2023). Carbon-source characteristics and their addition strategy are important factors affecting microbial development, water quality, and nutritional characteristics of bioflocs (Abakari et al., 2021). In the present study, the proximate composition of bioflocs differed among the three carbon-source treatments, indicating that the choice of carbon source influenced the resulting biofloc composition.

The crude protein content was 19.23 ± 0.40% in WF, 18.18 ± 0.50% in RB, and 15.64 ± 0.52% in MOL. Although WF had the highest numerical protein content, it did not differ significantly from RB, whereas MOL had significantly lower protein content. This pattern is consistent with the greater nutritional contribution of complex carbohydrate sources compared with readily available simple carbohydrates reported in previous biofloc studies (Rajkumar et al., 2016). Biofloc protein originates not only from the added carbon source but also from the microbial biomass that develops in the culture system. Consequently, differences in substrate composition, microbial growth, and environmental conditions can contribute to variation in final biofloc protein content (Kuhn et al., 2016). Reported protein concentrations in bioflocs vary considerably among studies, with Crab et al. (2009) reporting values ranging from approximately 28% to 58% of dry weight under different experimental conditions. The lower protein concentrations observed in the present study therefore fall within the broad variability reported for biofloc systems.

Protein is an important nutrient for fish growth because it supplies amino acids required for tissue synthesis and maintenance. Therefore, the higher protein concentrations observed in WF and RB bioflocs may potentially increase their contribution as a supplementary nutrient source. However, the protein content of biofloc should not be directly equated with the protein requirement of a complete formulated diet. The nutritional contribution of biofloc depends on the quantity consumed, protein digestibility, amino-acid composition, and the contribution of other dietary sources. Biofloc has been reported to provide supplementary protein and other nutrients to cultured fish, but its nutritional value varies according to microbial and system characteristics (Wei et al., 2016; Abakari et al., 2022; McCusker et al., 2023). Thus, the present results indicate differences in biofloc protein concentration but do not establish the amount of protein actually available to the fish.

Crude lipid content was approximately 1% in all treatments and did not differ significantly among carbon sources (*p* = 0.468). Lipids are important sources of metabolic energy and essential fatty acids in fish nutrition. However, total lipid concentration alone does not indicate the quality of the lipid fraction, because fatty-acid composition can differ even when total lipid concentrations are similar. Therefore, although the present study showed no significant difference in total lipid concentration among treatments, differences in fatty-acid profiles cannot be excluded. Fatty-acid composition was not determined in the present study and should therefore be considered when evaluating the nutritional contribution of these bioflocs in future studies. Similarly, Jauncey (2000) discussed the dietary protein and lipid requirements of tilapia, while Chou and Shiau (1996) investigated the effects of dietary lipid concentration on growth in juvenile hybrid tilapia. These dietary requirements provide a useful reference, but the proximate composition of bioflocs should not be directly compared with that of a completely formulated diet.

Crude fibre, ash, moisture, and calculated carbohydrate contents also differed among treatments. Fibre content was 2.99 ± 0.33% in WF, 6.25 ± 0.23% in RB, and 7.37 ± 0.26% in MOL. The higher fibre content observed in RB and MOL compared with WF is broadly consistent with the greater contribution of structural carbohydrates in some complex carbohydrate sources (Dauda et al., 2017). However, the final fibre concentration of bioflocs cannot be attributed directly to the original carbon source because the collected material contains microbial biomass and other organic particles. The nutritional significance of fibre should therefore be interpreted in relation to the overall composition and digestibility of the biofloc rather than fibre concentration alone. Higher fibre does not necessarily indicate poor nutritional quality, although excessive or poorly digestible fibre can reduce the proportion of readily digestible nutrients available to fish.

Ash content was highest in WF (4.19 ± 0.10%), followed by RB (1.49 ± 0.04%) and MOL (0.48 ± 0.08%), while moisture content was also highest in WF. Ash represents an inorganic fraction of the biofloc and may include minerals, however total ash content does not provide information about the identity, concentration, or bioavailability of individual minerals. Therefore, the higher ash concentration in WF should not be interpreted directly as a greater supply of nutritionally available minerals. Similarly, differences in moisture influence the concentration of nutrients on a wet-weight basis. Because the present proximate values are expressed on a dry-matter basis, the effect of differences in moisture is reduced when comparing the nutritional composition of the treatments.

Calculated carbohydrate content ranged from 75.22 ± 0.45% to 82.52 ± 0.23%, with MOL showing the highest value and WF the lowest. MOL exhibited the highest calculated carbohydrate fraction among the treatments; however, this value does not indicate the proportion of readily available sugars or digestible carbohydrates. Because carbohydrate content was estimated by difference, the reported values include crude fibre and should not be interpreted as directly measured digestible carbohydrate content. Overall, the differences observed in protein, fibre, ash, moisture, and carbohydrates demonstrate that carbon-source selection affected the proximate composition of the resulting bioflocs. Nevertheless, proximate composition alone does not fully describe nutritional quality, which is also influenced by digestibility, amino-acid and fatty-acid composition, and the amount of biofloc consumed by the fish.

The SEM analysis showed qualitative differences in the morphology of bioflocs among the carbon-source treatments. WF bioflocs showed a relatively spongier appearance, MOL bioflocs appeared more compact, and RB bioflocs displayed micro-canalicular structures. Spherical or irregularly shaped bacterial cells were also visible on the biofloc surfaces, and greater structural detail was apparent at higher magnifications. Differences in biofloc morphology may arise from variation in microbial communities, extracellular polymeric substances, substrate characteristics, and the physical conditions under which aggregates develop (Abakari et al., 2022; McCusker et al., 2023). The observed differences therefore provide morphological evidence that carbon sources were associated with somewhat different biofloc structures. However, the SEM analysis in the present study was qualitative and did not quantify porosity, aggregate size, or structural stability. The observed differences should consequently be regarded as morphological characteristics rather than direct evidence that one treatment produced a more stable or functionally superior biofloc structure.

The microbial community analysis of the RB biofloc sample showed that Proteobacteria was the predominant phylum, accounting for 54.16% of the reported relative abundance, followed by Cyanobacteria (42.87%) and Actinobacteria (0.93%). Bacteroidetes and Firmicutes occur at much lower relative abundances. The predominance of Proteobacteria is consistent with previous investigations of microbial communities in BFT systems (Abakari et al., 2022; McCusker et al., 2023). A recent comparison of floc-associated and free-living bacterial communities also reported contrasting microbial community structures, with Proteobacteria predominating in the floc-associated community (Rajeev et al., 2023). These findings highlight the importance of considering the microbial community associated specifically with the biofloc rather than assuming that the microbial composition of the surrounding water is identical to that of the floc.

The high relative abundance of Proteobacteria may be relevant to biofloc functioning because this phylum contains metabolically diverse bacteria capable of utilizing organic substrates and participating in different processes involved in carbon and nitrogen transformation. Such microbial processes can contribute to the conversion and assimilation of organic matter and nitrogenous compounds within BFT systems (Martinez-Porchas and Vargas-Albores 2017, Abakari et al., 2022). However, these functions are performed by particular taxa and cannot be assigned to the entire phylum. Therefore, the predominance of Proteobacteria suggests a potentially important role in microbial processing within the RB.

Many cyanobacteria are photosynthetic and can contribute to organic biomass production through carbon fixation, while certain taxa are capable of biological nitrogen fixation. Thus, their relatively high abundance may indicate a potentially important contribution to primary production and nutrient cycling within the sampled biofloc. However, these functions are taxon-specific and depend on environmental conditions. The relative abundance of Cyanobacteria therefore does not establish that carbon fixation or nitrogen fixation occurred at a particular rate in the present system. Similarly, the 40% relative abundance of Nostocaceae, the most abundant reported family, may be relevant because some members possess photosynthetic and nitrogen-fixing capabilities. Nevertheless, the abundance of Nostocaceae alone cannot establish nitrogen fixation or an increase in nitrogen availability in the biofloc.

Caulobacteraceae (12%) and Aurantimonadaceae (11%) were the next most abundant reported families, while Methylocystaceae, Hyphomicrobiaceae, Rhizobiaceae, and other lower-abundance groups were also detected. Some members of these groups are associated with aquatic and surface-associated microbial communities and may participate in the transformation of organic substrates. Their presence therefore contributes to the taxonomic complexity of the RB biofloc community. However, relative abundance should not be interpreted as a direct measurement of microbial activity or function. The microbial community results should consequently be considered descriptive and indicative of potential ecological roles rather than direct evidence of specific nutrient transformations.

An important limitation is that microbial community analysis was performed only for the RB biofloc sample. Therefore, these results cannot demonstrate that RB produced a more favourable microbial community than WF or MOL. A comparative conclusion regarding the effect of carbon source on microbial community structure would require sequencing of bioflocs from all three treatments. However, these limitations do not reduce the descriptive value of the RB.

One of the objectives of the present study was to determine whether different carbon sources affected the growth performance of *O. mossambicus*. The biofloc treatments produced higher total weight gain than the control, with TWG ranging from 79.63 ± 0.71% to 90.52 ± 0.39% in the BFT treatments compared with 74.04 ± 1.30% in the control. The Tukey HSD comparison showed that TWG was significantly lower in the control than in the biofloc treatments, while WF and MOL did not differ significantly and RB produced the highest value. These findings are consistent with previous studies demonstrating improved tilapia growth in biofloc systems compared with clear-water culture (Azim & Little, 2008; Long et al., 2015). Azim and Little (2008) reported higher net fish production in BFT tanks and attributed this improvement partly to the utilization of biofloc as an additional food source. Biofloc microorganisms can provide supplementary protein, lipids, vitamins, minerals, and other nutrients when consumed by cultured fish (Abakari et al., 2022; McCusker et al., 2023).

In the present study, the RB treatment resulted in approximately a 16% increase in individual fish weight at harvest compared with the control, whereas the least-performing MOL treatment showed an approximately 5% increase. The superior performance of RB may reflect differences in the nutritional composition and microbial characteristics of the associated biofloc, although the present study does not allow a specific mechanism to be established. Importantly, WF had numerically higher protein and lower fibre than RB, yet RB produced the highest growth performance. This indicates that proximate composition alone cannot explain the observed differences in fish growth. Differences in biofloc availability, consumption, digestibility, microbial composition, or other unmeasured nutritional characteristics may also have contributed.

The specific growth rate (SGR) is commonly used to describe the relative rate of biomass increase over time. In the present study, SGR ranged from 2.84 ± 0.06% to 4.21 ± 0.074% among the treatments, while the control showed the lowest value (2.41 ± 0.01%). The RB treatment had the highest SGR and was the only treatment that differed significantly from the control. Feed conversion ratio (FCR) provides an indication of feed-use efficiency, with a lower FCR generally indicating that less feed was required to produce a given amount of fish biomass. The control showed the highest FCR (1.08 ± 0.02), whereas RB had the lowest FCR (0.58 ± 0.00). Thus, the lower FCR observed in RB indicates more efficient feed utilization under the conditions of the present experiment. However, because biofloc consumption was not directly quantified, the lower FCR cannot be attributed solely to direct consumption of biofloc. The improved FCR may reflect the combined effects of supplementary microbial biomass, nutrient recycling, and changes in the culture environment.

The significant variation in survival between treatments was also a key finding of this present study. The analysis indicated the lowest mortality rates in MOL, while WF treatments had the highest, followed by the control and RB treatments. These differences are particularly relevant when interpreting growth performance and FCR. Although RB produced the highest reported total weight gain and specific growth rate, its survival was lower than that observed in MOL. High mortality may reduce the number of fish in each tank and the competition for food. As a result, the surviving fish may grow better, but this does not necessarily mean that the total fish production is higher.

Differences in water quality and microbial activity may have contributed to the observed variation in survival. In particular, the WF treatment exhibited the lowest mean dissolved oxygen concentration among the experimental groups. However, the available measurements do not establish whether oxygen availability, nitrogenous waste, or other environmental or physiological factors caused the observed mortality. Therefore, the underlying causes remain uncertain. Altogether, these findings highlight the importance of evaluating survival alongside growth performance and feed utilization when assessing the suitability of different carbon sources for biofloc-based tilapia culture.

Water temperature, pH, dissolved oxygen (DO), and total ammonia nitrogen (TAN) are important variables influencing both fish performance and microbial processes in BFT systems. Temperature affects fish metabolism and growth as well as microbial activity, including processes involved in nitrogen transformation. The temperature of the treatment and control tanks remained between approximately 27°C and 29 °C during the experiment, which was within the reported favorable range for tilapia growth (El-Sayed, 2006a). It also remained within a temperature range generally considered suitable for microbial activity in BFT systems (De Schryver et al., 2008). Maintaining temperature within a suitable range was therefore important for both fish performance and development of the biofloc community. Although temperature varied significantly over time (p < 0.001), no significant overall differences were observed among treatments (p = 0.396), and temperatures remained within a relatively narrow range throughout the experimental period.

The pH of the culture water ranged between approximately 5 and 7 during the experimental period. pH is important in BFT because it affects fish physiology as well as microbial processes, including nitrification. Changes in pH can also influence the proportion of un-ionized ammonia (NH3), which is more toxic to fish than ionized ammonium (NH4+). *O. mossambicus* is relatively tolerant of a broad pH range, but maintaining a suitable and stable pH is important for both fish welfare and microbial activity. In the present study, pH did not differ significantly among the treatments. However, a significant treatment × time interaction (p = 0.011) indicated that the temporal patterns of pH variation differed among treatments.

Overall DO concentrations differed significantly among treatments (p = 0.038), with the highest mean concentration recorded in the control (7.382 ± 0.344 mg/L), followed by MOL (6.759 ± 0.391 mg/L), RB (6.458 ± 0.104 mg/L) and WF (5.944 ± 0.063 mg/L). Although DO vary significantly over time (p = 0.004), the treatment × time interaction did not reach statistical significance (p = 0.051). The lower DO concentrations observed in the BFT treatments, particularly WF and RB, are consistent with greater microbial respiration associated with increased microbial biomass. Microbial growth and organic-matter degradation require oxygen, and increased microbial activity can therefore increase oxygen demand in biofloc systems (Emerenciano et al., 2012; Abakari et al., 2022). The lower DO in the BFT treatments should consequently not be interpreted as evidence of poorer system performance by itself, but it emphasizes the importance of maintaining sufficient aeration to support both fish respiration and microbial processes.

The TAN results provide additional evidence of the water-quality effects associated with the BFT treatments (Liu et al., 2025). In the control tanks, TAN concentrations began to increase after approximately the fourth week, and 60 - 70% water exchange was subsequently used to manage the increasing ammonia concentration. In contrast, the BFT treatments were operated without routine water exchange and showed lower TAN concentrations over the culture period. Carbon supplementation can stimulate microbial assimilation of inorganic nitrogen into microbial biomass, while nitrifying microorganisms can further contribute to nitrogen transformation in established BFT systems (Abakari et al., 2021, 2022; McCusker et al., 2023). Similar reductions in TAN and other inorganic nitrogen compounds following carbohydrate addition have been reported in previous BFT studies (Rajkumar et al., 2016). The analysis revealed significant differences in overall TAN concentrations among treatments, with the highest mean concentration recorded in the control and the lowest in MOL. Furthermore, repeated-measures ANOVA showed significant effects of time and a treatment × time interaction, indicating that TAN concentrations followed different temporal patterns among treatments. These findings suggest that biofloc treatments were associated with lower TAN concentrations, although the water exchange performed in the control tanks should be considered when interpreting these differences. Further pairwise comparisons would be required to determine which individual treatments differed significantly.

The lower DO concentrations observed in the BFT treatments, particularly WF and RB, may be associated with increased microbial respiration resulting from microbial growth and utilization of the added organic carbon. In BFT systems, organic carbon supplementation promotes the growth of heterotrophic microorganisms, which can assimilate inorganic nitrogen into microbial biomass and contribute to the formation of bioflocs (De Schryver et al., 2008; Abakari et al., 2022). Therefore, increased microbial activity can simultaneously increase oxygen consumption and contribute to the removal of inorganic nitrogen from the water column. In the present study, the lower DO concentrations observed in the carbon-supplemented treatments occurred together with generally lower TAN concentrations than those observed in the control, where TAN increased after the fourth week and required 60-70% water exchange. This pattern is consistent with active microbial processes contributing to nitrogen assimilation in the BFT treatments. However, microbial biomass production, nitrogen assimilation rates, and oxygen consumption were not directly measured in the present study; therefore, this proposed mechanism should be considered an interpretation of the observed water-quality pattern rather than a directly demonstrated process.

Overall, the present study demonstrates that the choice of carbon source influenced biofloc proximate composition and was associated with differences in biofloc morphology and fish growth performance. RB produced the highest TWG and SGR and the lowest FCR among the tested BFT treatments, while maintaining water-quality conditions without routine water exchange. The nutritional composition of the RB biofloc, together with its microbial community, may have contributed to its performance; however, the present data do not allow these factors to be separated or a causal mechanism to be established. In particular, the microbial analysis was conducted only on RB bioflocs, and biofloc consumption, digestibility, amino-acid composition, fatty-acid profile, and nutrient retention were not determined. Therefore, RB should be considered a promising carbon source for BFT culture of *O. mossambicus* under the conditions tested. Further comparative studies incorporating microbial community analysis across all carbon sources and direct assessment of biofloc nutritional availability would help clarify the mechanisms underlying the improved performance observed with RB.

## CONCLUSION

The present study demonstrated that the choice of carbon source influenced the proximate composition and morphological characteristics of bioflocs and was associated with differences in the zootechnical performance of *O. mossambicus*. Among the tested carbon sources, RB-based biofloc resulted in the highest total weight gain and specific growth rate and the lowest feed conversion ratio, while maintaining favourable water-quality conditions without routine water exchange. These findings suggest that rice bran is a promising and cost-effective carbon source for biofloc-based culture of *O. mossambicus*. Overall DO and TAN concentrations differed significantly among treatments, while the repeated-measures analysis revealed significant treatment-dependent temporal variations in pH and TAN, highlighting differences in water-quality responses among the experimental groups. The improved growth performance observed in the RB treatment may be associated with the combined effects of biofloc development, nutrient recycling, and the supplementary nutritional contribution of microbial biomass. However, further studies evaluating biofloc consumption, digestibility, amino-acid and fatty-acid composition, and nutrient retention are required to determine its contribution to fish nutrition and to clarify the mechanisms underlying the improved performance observed with rice bran. However, although RB showed the highest growth performance, MOL resulted in the highest reported survival rate. Therefore, both growth performance and survival should be considered when evaluating the suitability of different carbon sources for biofloc systems. Further studies are needed to assess overall fish production and feed efficiency while accounting for mortality.

## ACKNOWLEDGEMENT

Inland Aquatic Resources and Aquaculture Division (IARAD) in National Aquatic Resources Research and Development Agency (NARA), Sri Lanka.

Department of Material Science and Engineering in University of Moratuwa would be acknowledged for providing the sample analysis facilities for SEM.

## STATEMENTS & DECLARATIONS

### Availability of data and materials

All authors declare that all data and materials as well as software application support the published claims and comply with field standards. All data generated or analysed during this study are included in this published article.

### Ethical Approval

The present study involved common food fish in Sri Lanka. According to Sri Lankan legislation, neither approval from the ethics committee nor informed consent from the study population is required. Thus, fish rearing, all the experiments and anaesthetizing techniques were demonstrated a high standard (best practice) and in strict accordance with the animal welfare guidelines.

### Consent to Participate

All authors give their consent for the participation to publish in the above Journal and Article.

### Consent for Publication

All authors give their consent for the publication of identifiable details, which can include photograph(s) and/or images and/or tables/graphs and/or details within the text to be published in the above Journal and Article.

### Authors Contributions

All authors contributed to the study conception and design. Material preparation, data collection and analysis were performed by Ms. M.A.A. Prasasthi. The first draft of the manuscript was written by Ms. M.A.A. Prasasthi and all authors commented on previous versions of the manuscript. All authors read and approved the final manuscript.

### Funding

The authors declare that no funds, grants, or other support were received during the preparation of this manuscript. Further authors have no relevant financial or non-financial interests to disclose.

### Competing Interests

The authors declare that they have no known competing financial interests or personal relationships that could have appeared to influence the work reported in this paper.

## Notes

### Competing Interest Statement

The authors have declared no competing interest.

